# Progranulin deficiency impairs postnatal maturation of thalamic inhibitory neurons and alters disease-relevant behaviors

**DOI:** 10.64898/2026.12.14.773986

**Authors:** Heng Li, Robert Bass, Alicia F. Brantley, Baoji Xu

**Affiliations:** Department of Neuroscience, The Herbert Wertheim UF Scripps Institute for Biomedical Innovation & Technology, University of Florida, Jupiter, FL, USA; Skaggs Graduate School of Chemical and Biological Sciences, The Scripps Research Institute, La Jolla, CA 92037, USA; Mouse Behavior Core, The Herbert Wertheim UF Scripps Institute for Biomedical Innovation & Technology, University of Florida, Jupiter, FL, USA

## Abstract

Heterozygous loss-of-function mutations in the *GRN* gene cause progranulin haploinsufficiency and frontotemporal dementia (FTD), which is characterized by selective neurodegeneration in the frontal and temporal lobes and behavioral abnormalities. Although thalamocortical dysfunction has been documented in patients with FTD and in mouse models, the early cellular alterations underlying this dysfunction remain poorly understood. Here, we show that progranulin deficiency disrupts the postnatal development of parvalbumin (PV)-expressing inhibitory neurons in a region-specific manner. Both *Grn*^+/−^ and *Grn*^−/−^ mice exhibit reduced PV-positive neuron density in the thalamic reticular nucleus (TRN), auditory cortex, and inferior colliculus, with sex-dependent effects in the auditory regions. In the TRN, these deficits emerge during early postnatal development and persist into adulthood. Genetic labeling of GABAergic neurons reveals that PV expression is reduced by approximately 50% in both mutant genotypes, whereas overall GABAergic neuron density is modestly reduced in *Grn*^−/−^ mice but remains unchanged in *Grn*^+/−^ mice. Furthermore, progranulin deficiency alters GABAergic neuron density and the proportion of somatostatin-expressing neurons in specific TRN subregions, suggesting disrupted neuronal maturation and neurochemical organization. These neuronal abnormalities are associated with increased susceptibility to convulsant-induced seizures in juvenile *Grn*^+/−^ and *Grn*^−/−^ mice and increased impulsivity-like behavior in *Grn*^+/−^ mice at 6 months of age. Together, our findings identify region-specific impairments in inhibitory neuron development as previously unrecognized early alterations associated with progranulin deficiency and suggest that these developmental abnormalities may establish a vulnerability to subsequent circuit dysfunction and behavioral impairments in FTD caused by progranulin haploinsufficiency.

**SIGNIFICANCE:** Mutations in the *GRN* gene account for 5–20% of familial frontotemporal dementia (FTD), a common early-onset dementia. How progranulin haploinsufficiency leads to selective neurodegeneration and behavioral dysfunction remains poorly understood. Here, we identify region-specific deficits in parvalbumin-expressing inhibitory neurons during early postnatal development in progranulin-deficient mice. In the thalamic reticular nucleus, progranulin haploinsufficiency markedly reduces parvalbumin expression without reducing overall neuronal density and alters the neurochemical composition of inhibitory neurons. These early neuronal abnormalities are associated with increased seizure susceptibility during juvenile development and increased impulsivity-like behavior in adulthood. Our findings suggest that progranulin haploinsufficiency disrupts the postnatal maturation of inhibitory neurons, potentially establishing a developmental vulnerability to subsequent circuit dysfunction and behavioral abnormalities in FTD.

## INTRODUCTION

Loss-of-function mutations in the *GRN* gene cause distinct neurodegenerative disorders depending on the extent of progranulin deficiency (1–3). Progranulin, encoded by *GRN*, is a secreted protein expressed by microglia and neurons in the central nervous system and plays important roles in neuronal survival, neurite outgrowth, lysosomal function, and immune regulation (4–6). Homozygous loss-of-function mutations in *GRN*, which result in complete progranulin deficiency, cause neuronal ceroid lipofuscinosis 11 (NCL11), a rare lysosomal storage disorder characterized by visual impairment, seizures, cerebellar ataxia, and cognitive decline, with symptom onset ranging from 3 to 25 years of age (2, 7, 8). In contrast, heterozygous loss-of-function mutations in *GRN*, which reduce progranulin expression by approximately 50%, cause frontotemporal dementia (FTD), the second most common form of dementia in individuals younger than 65 years (9–11). Patients with FTD exhibit diverse clinical manifestations, including behavioral disinhibition, apathy, executive dysfunction, language impairment, and parkinsonism, often accompanied by progressive atrophy of the frontal and temporal lobes (9, 10, 12, 13). Despite substantial progress in understanding the molecular pathology of FTD, no disease-modifying treatment has been approved. Identifying early pathogenic alterations that precede overt neurodegeneration is therefore critical for understanding disease mechanisms and developing effective therapeutic strategies.

Emerging evidence implicates thalamocortical circuit dysfunction in the pathogenesis of *GRN*-associated FTD (FTD-GRN). Single-nucleus RNA sequencing of postmortem brain tissues from patients with FTD-GRN revealed selective loss of frontal cortical parvalbumin (PV)-expressing interneurons and thalamic inhibitory neurons, suggesting impaired inhibitory signaling may contribute to thalamocortical circuit dysfunction (14). Furthermore, functional magnetic resonance imaging studies detected increased thalamocortical connectivity in presymptomatic *GRN* mutation carriers, indicating that circuit abnormalities emerge before the onset of clinical symptoms (15). Consistent with these observations, aged *Grn*^−/−^ mice exhibited thalamic excitatory neuron loss and reduced inhibitory synaptic inputs from the thalamic reticular nucleus (TRN) to the ventral thalamus, accompanied by increased excitability of thalamic relay neurons (16, 17). Similarly, *Grn*^+/−^ mice display abnormal activity in the mediodorsal thalamic nucleus‒medial prefrontal cortex circuit and impaired feedforward inhibition in the medial prefrontal cortex (18). The TRN, a GABAergic nucleus that provides inhibitory input to thalamic relay neurons, plays a critical role in regulating thalamocortical activity, sensory processing, attention, and sleep. These findings raise the possibility that dysfunction of TRN inhibitory neurons contributes to thalamocortical circuit abnormalities in progranulin-deficient brains. However, the cellular alterations responsible for these circuit abnormalities and when they first emerge remain unknown.

Previous studies have documented several pathological abnormalities in *Grn*^−/−^ mice, including gliosis, cytoplasmic accumulation of ubiquitinated TAR DNA-binding protein 43 kDa (TDP-43), lipofuscin deposition, and thalamic neurodegeneration, predominantly after 12 months of age (17, 19, 20). However, these late-onset pathological changes cannot readily explain the behavioral abnormalities that emerge much earlier. *Grn*^−/−^ mice exhibit impaired sociability as early as 1 month of age, increased anxiety by 3 months, depressive-like behavior by 4 months, and compulsive behavior by 12 months (16, 19–21). Similarly, *Grn*^+/−^ mice develop social behavioral deficits by 6 months of age despite the absence of reported overt neuropathological alterations (19). These observations suggest that progranulin deficiency may disrupt neuronal development or circuit function long before the appearance of classical neurodegenerative pathology. Moreover, existing mouse models do not fully recapitulate the clinical manifestations of NCL11 and FTD-GRN. In particular, seizures, a prominent feature of NCL11, and behavioral disinhibition, a characteristic symptom of FTD-GRN (8, 9), have not been well established in the corresponding mouse models. Identifying early cellular abnormalities and their functional consequences may therefore provide a mechanistic link between progranulin deficiency and disease-relevant neurological and behavioral phenotypes.

Here, we demonstrate that progranulin deficiency disrupts the postnatal maturation of PV-expressing inhibitory neurons in a region-specific manner. In the thalamic reticular nucleus (TRN), where PV expression normally increases substantially during the second and third postnatal weeks, PV expression was reduced by more than 40% in both *Grn*^+/−^ and *Grn*^−/−^ mice, whereas a modest reduction in GABAergic neuron number was observed only in *Grn*^−/−^ mice. Reduced PV expression or PV-positive neuron density was also observed in the inferior colliculus and auditory cortex of male, but not female, *Grn* mutant mice, whereas PV expression was preserved in the somatosensory cortex and hippocampus of both sexes. These findings indicate that progranulin deficiency preferentially affects specific populations of PV-expressing neurons, primarily by altering their molecular maturation rather than causing widespread neuronal loss. Furthermore, progranulin-deficient mice exhibited increased seizure susceptibility, impulsive behavior, and mild sleep disturbances, phenotypes relevant to the clinical manifestations of NCL11 and FTD-GRN. Our findings identify region-selective impairment of inhibitory neuron maturation as an early consequence of progranulin deficiency and suggest a potential mechanism underlying neural circuit dysfunction in these disorders.

## RESULTS

### Region- and sex-specific reductions in PV-positive neuron density in *Grn*^−/−^ and *Grn*^+/−^ mice

We previously reported that the density of PV-expressing neurons in the inferior colliculus (IC) is reduced in male *Grn*^+/-^ mice at postnatal day 22 (P22) (22). To determine whether progranulin deficiency affects PV-expressing neurons in other brain regions and whether these effects depend on sex or *Grn* gene dosage, we examine PV-positive neurons in multiple brain regions of male and female wild-type (WT), *Grn*^+/−^, and *Grn*^−/−^ mice at P22.

The density of PV-positive neurons in the IC was reduced by approximately 20% and 40% in male *Grn*^+/−^ and *Grn*^−/−^ mice, respectively, compared with WT littermates (Fig. 1A, B). Similar reductions were observed in the auditory cortex (AC) of male *Grn*^+/−^ and *Grn*^−/−^ mice (Fig. 1E, F). In contrast, PV-positive neuron density was unchanged in the IC and AC of female *Grn*^+/−^ and *Grn*^−/−^ mice (Fig. 1C, D, G, and H). These findings indicate that progranulin deficiency reduces PV-positive neuron density in a gene dosage-dependent and male-specific manner in the IC and AC.

**Fig. 1.**
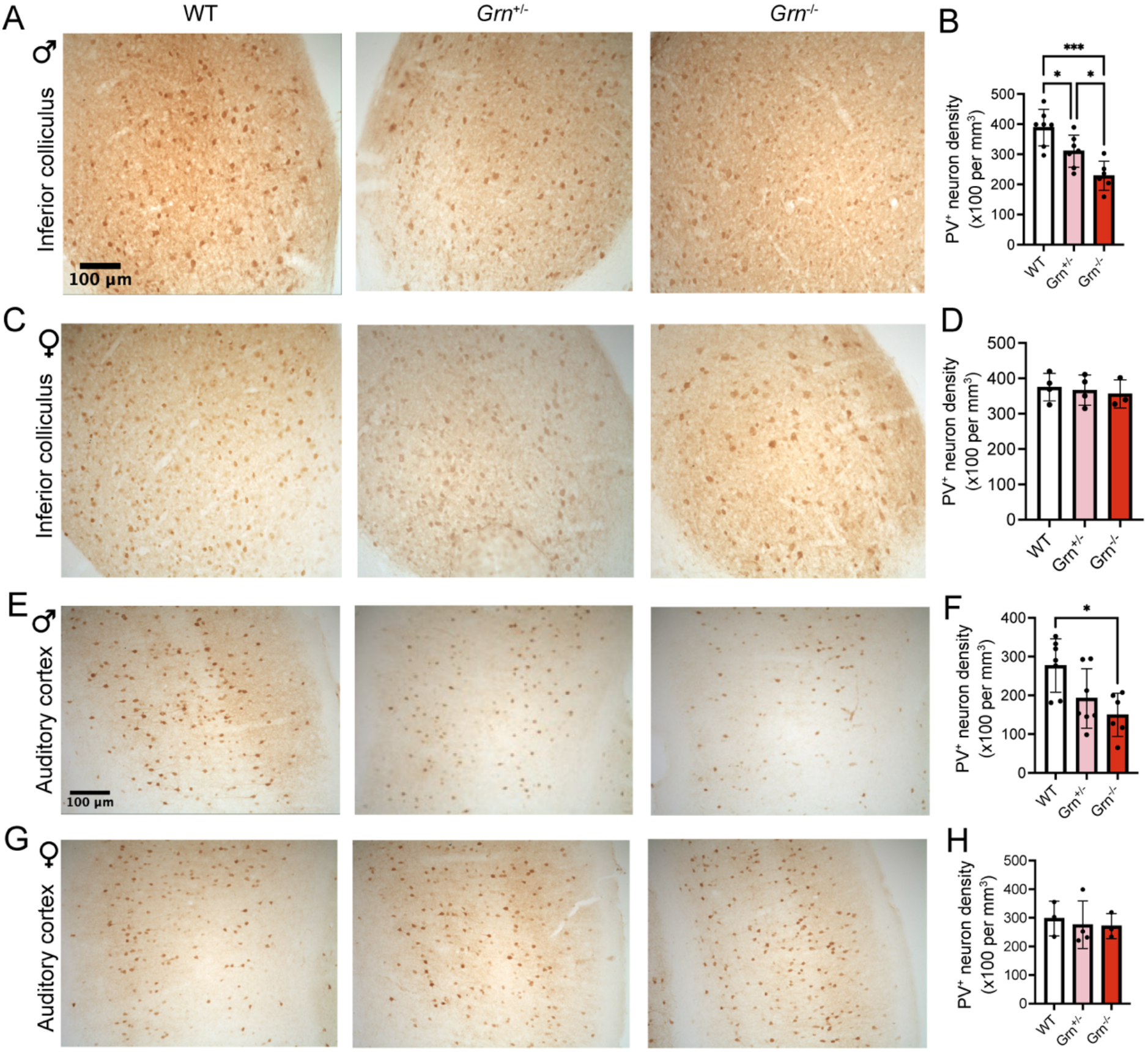
Progranulin deficiency reduces density of PV-positive neurons in the inferior colliculus (IC) and auditory cortex (AC) of male mice at P22. (A, C) Representative micrographs of PV immunohistochemistry in the IC of male (A) and female (C) WT, *Grn*^+/-^, and *Grn*^-/-^ mice at P22. (B, D) Density of PV-positive neurons in the IC of male (B) and female (D) mice at P22. (E, G) Representative micrographs of PV immunohistochemistry in the AC of male (E) and female (G) WT, *Grn*^+/-^, and *Grn*^-/-^ mice at P22. (F, H) Density of PV-positive neurons in the AC of male (F) and female (H) mice at P22. Males, n = 6-8 mice per group; females, n = 3-4 mice per group. Statistical significance was determined by one-way ANOVA followed by Tukey’s multiple comparisons test: *p<0.05 and ***p<0.001.

The density of PV-positive neurons in the TRN was also significantly reduced by approximately 24% and 37% in male *Grn*^+/−^ and *Grn*^−/−^ mice, respectively, compared with WT littermates (Fig. 2A, B), whereas TRN volumes were comparable among the three genotypes (Fig. 2C). Notably, unlike the male-specific reductions observed in the IC and AC, the reduction in PV-positive neuron density in the TRN was evident in both sexes. Like their male counterparts, female *Grn*^+/−^ and *Grn*^−/−^ mice exhibited significantly reduced PV-positive neuron density in the TRN without alterations TRN volume (Fig. 2D-F).

**Fig. 2.**
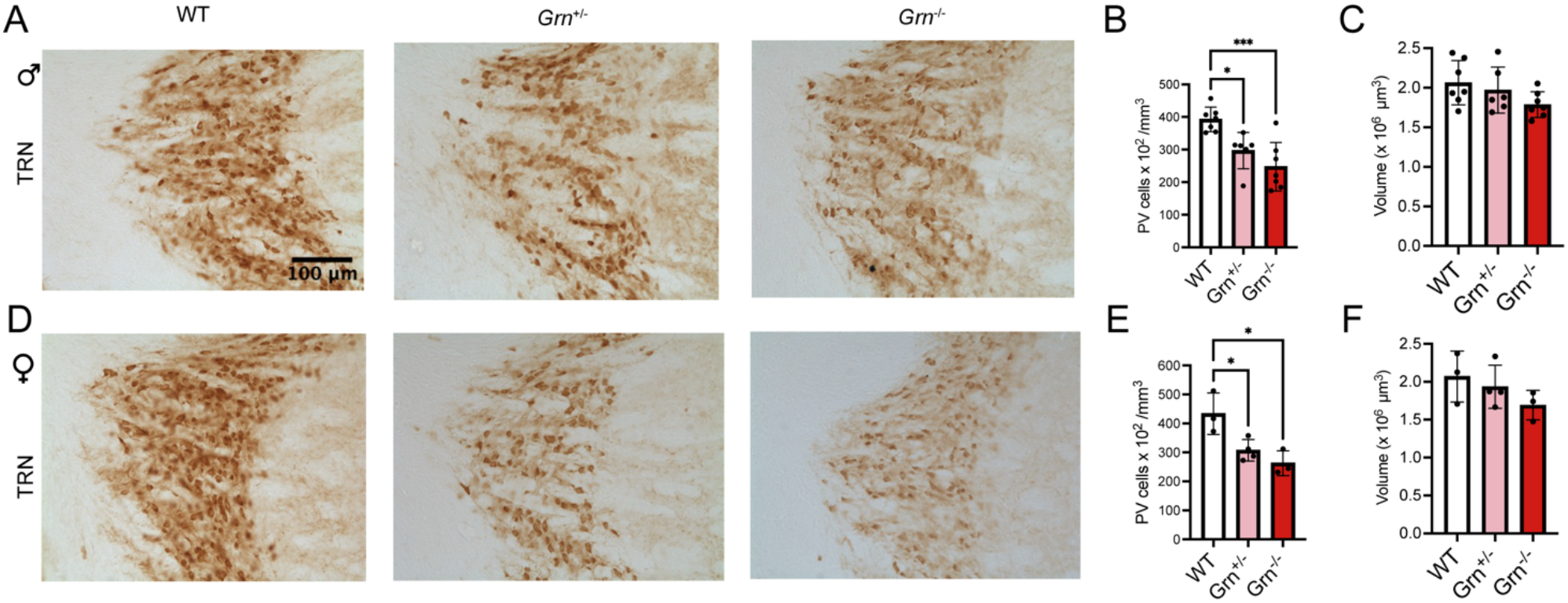
Progranulin deficiency reduces the density of PV-positive neurons in the TRN of both male and female mice at P22. (**A, D**) Representative micrographs of PV immunohistochemistry in the TRN of male (A) and female (D) WT, *Grn*^+/-^, and *Grn*^-/-^ mice at P22. (**B, E**) Density of PV-positive neurons in the TRN of male (B) and female (E) mice at P22. (**C, F**) Volume of the TRN in male (C) and female (F) WT, *Grn*^+/-^, and *Grn*^-/-^ mice at P22. Males, n = 6-8 mice per group; females, n = 3-4 mice per group. Statistical significance was determined by one-way ANOVA followed by Tukey’s multiple comparisons test: *p<0.05 and ***p<0.001.

The effects of progranulin deficiency on PV-positive neuron density were not uniform across the brain regions examined. We detected no significant changes in PV-positive neuron density in the hippocampal CA1 region, dentate gyrus, somatosensory cortex, or prelimbic cortex of male *Grn*^+/−^ and *Grn*^−/−^ mice at P22 (SI Appendix, Fig. S1). Collectively, these findings demonstrate that progranulin deficiency preferentially affects specific populations of PV-expressing neurons, with distinct patterns of sex dependence across brain regions.

### Developmental onset of reduced PV-positive neuron density in the TRN

The TRN is a thin, shell-like structure of GABAergic neurons that surrounds much of the thalamus and consists almost exclusively of PV-expressing neurons, serving as a critical gatekeeper of information flow to the cerebral cortex (23, 24). TRN dysfunction has been implicated in a range of behavioral abnormalities in mice, including hyperactivity and impulsivity, attentional deficits, sleep disturbance, altered sensory processing, and impaired social memory (25–29), several of which are relevant to the behavioral manifestations of FTD (30). Given the relevance of TRN function to FTD-associated behavioral abnormalities and the observation that reduced PV-positive neuron density occurs in both male and female *Grn* mutant mice (Fig. 2), consistent with FTD-GRN affecting both men and women (31), we focused our subsequent investigations on PV-expressing neurons in the TRN.

Most TRN neurons begin to express PV during the second postnatal week (32, 33). To determine the developmental onset of reduced PV-positive neuron density, we performed PV immunohistochemistry on brain sections from male WT, *Grn*^+/−^, and *Grn*^−/−^ mice at P10 and P14 (Fig. 3A, B). To facilitate the detection of low levels of PV expression in the developing brain, we extended the chromogenic reaction time during immunohistochemical staining. Stereological analyses revealed that PV-positive neuron density in the TRN was comparable among the three genotypes at P10 but was significantly lower in *Grn*^−/−^ mice than in either WT or *Grn*^+/−^ mice at P14 (Fig. 3D, E). At P14, *Grn*^+/−^ mice also exhibited a reduction in PV-positive neuron density relative to WT littermates, although the difference did not reach statistical significance (Fig. 3E; p = 0.0797). Together with our observations at P22 (Fig. 2), these findings indicate that the reduction in PV-positive neuron density in the TRN becomes evident during the second postnatal week in *Grn*^−/−^ mice and the third postnatal week in *Grn*^+/−^ mice, suggesting that the developmental onset of this phenotype depends on the degree of progranulin deficiency.

**Fig. 3.**
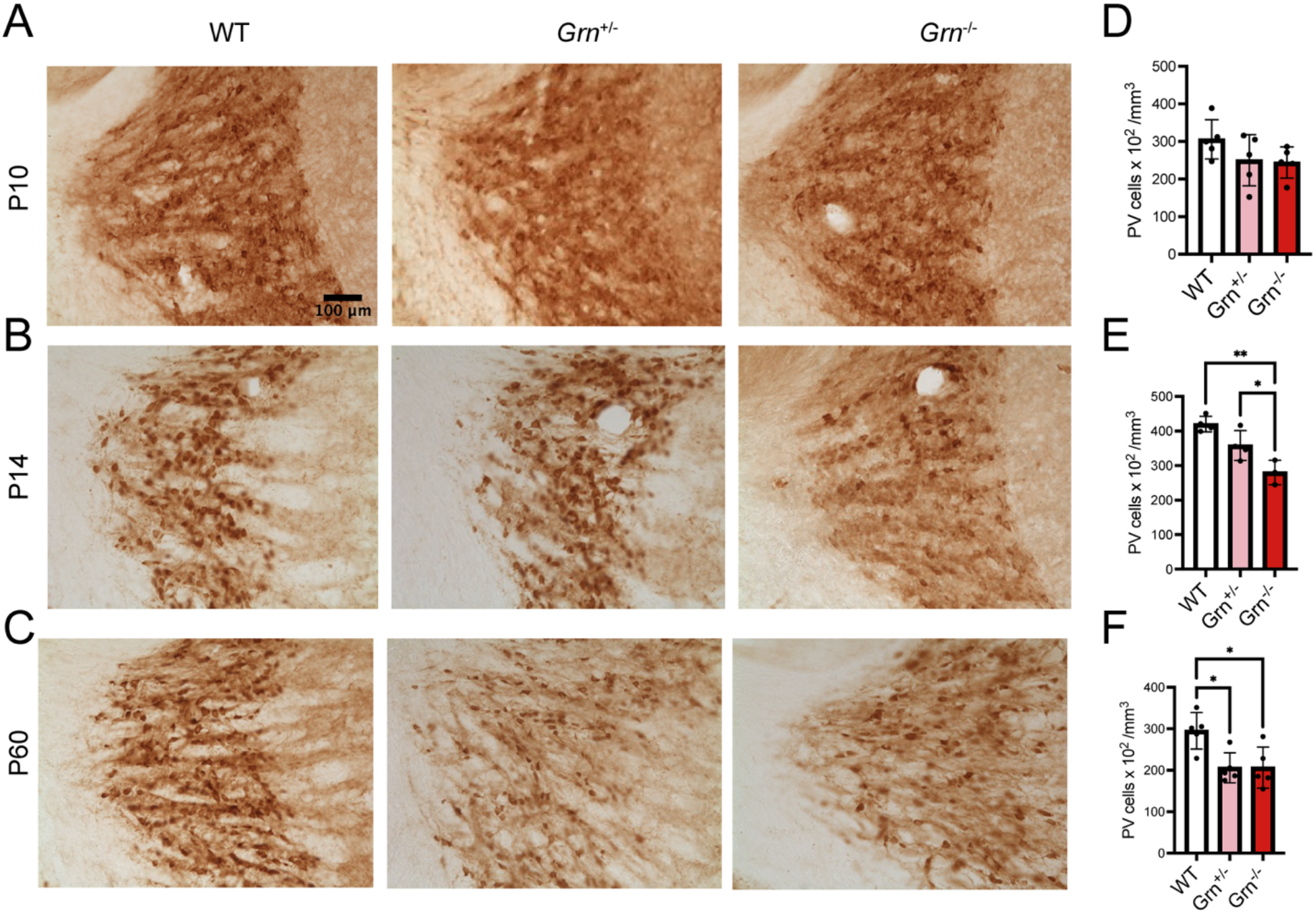
Developmental onset of reduced PV-positive neuron density in the TRN of male mice. (**A-C**) Representative micrographs of PV immunohistochemistry in the TRN of male WT, *Grn*^+/-^, and *Grn*^-/-^ mice at P10, P14, and P60. (**D-F**) Density of PV-positive neurons in the TRN of male WT, *Grn*^+/-^, and *Grn*^-/-^ mice at P10, P14, and P60. n = 6-8 mice per group. Statistical significance was determined by one-way ANOVA followed by Tukey’s multiple comparisons test: *p<0.05 and **p<0.01.

We next investigated whether the reduction in PV-positive neuron density reflected a transient delay in neuronal maturation by examining the TRN of young adult male mice at P60 (Fig. 3C). Stereological analyses revealed that PV-positive neuron density in the TRN remained reduced by approximately 23% in both *Grn*^+/−^ and *Grn*^−/−^ mice compared with WT littermates (Fig. 3F). The persistence of this phenotype into adulthood suggests that progranulin deficiency causes excess neuronal loss and/or a sustained impairment in developmental upregulation of PV expression in TRN neurons rather than a transient delay in neuronal maturation.

### Progranulin deficiency increases apoptosis in the TRN

The reduction in PV-positive neuron density in *Grn*^+/−^ and *Grn*^−/−^ mice could result from increased neuronal death, reduced PV expression, or both. To assess the contribution of apoptosis to this phenotype, we performed immunohistochemistry on TRN sections from P14 mice using antibodies against PV and cleaved caspase-3 (Casp3), a marker of apoptosis, (Fig. 4A). The number of apoptotic cells in the TRN was increased in both *Grn*^+/−^ and *Grn*^−/−^ mice compared with WT littermates (Fig. 4B). Although the number of apoptotic PV-positive neurons tended to increase in both mutant genotypes, neither increase reached statistical significance (Fig. 4C). Given that progranulin is highly expressed in microglia, we next examined whether progranulin deficiency increased microglial apoptosis by immunostaining TRN sections for Casp3 and Iba1, a microglial marker (Fig. 4D). The number of apoptotic microglia in the TRN was more than threefold higher in *Grn*^−/−^ mice than in WT littermates, accounting for most of the increase in apoptotic cells in *Grn*^−/−^ mice at P14 (Fig. 4E, F). These findings suggest that increased neuronal apoptosis at P14 is unlikely to fully account for the reduction in PV-positive neuron density in the TRN of Grn mutant mice. Instead, this phenotype may largely reflect reduced PV expression, although increased neuronal apoptosis at other developmental stages cannot be excluded.

**Fig. 4.**
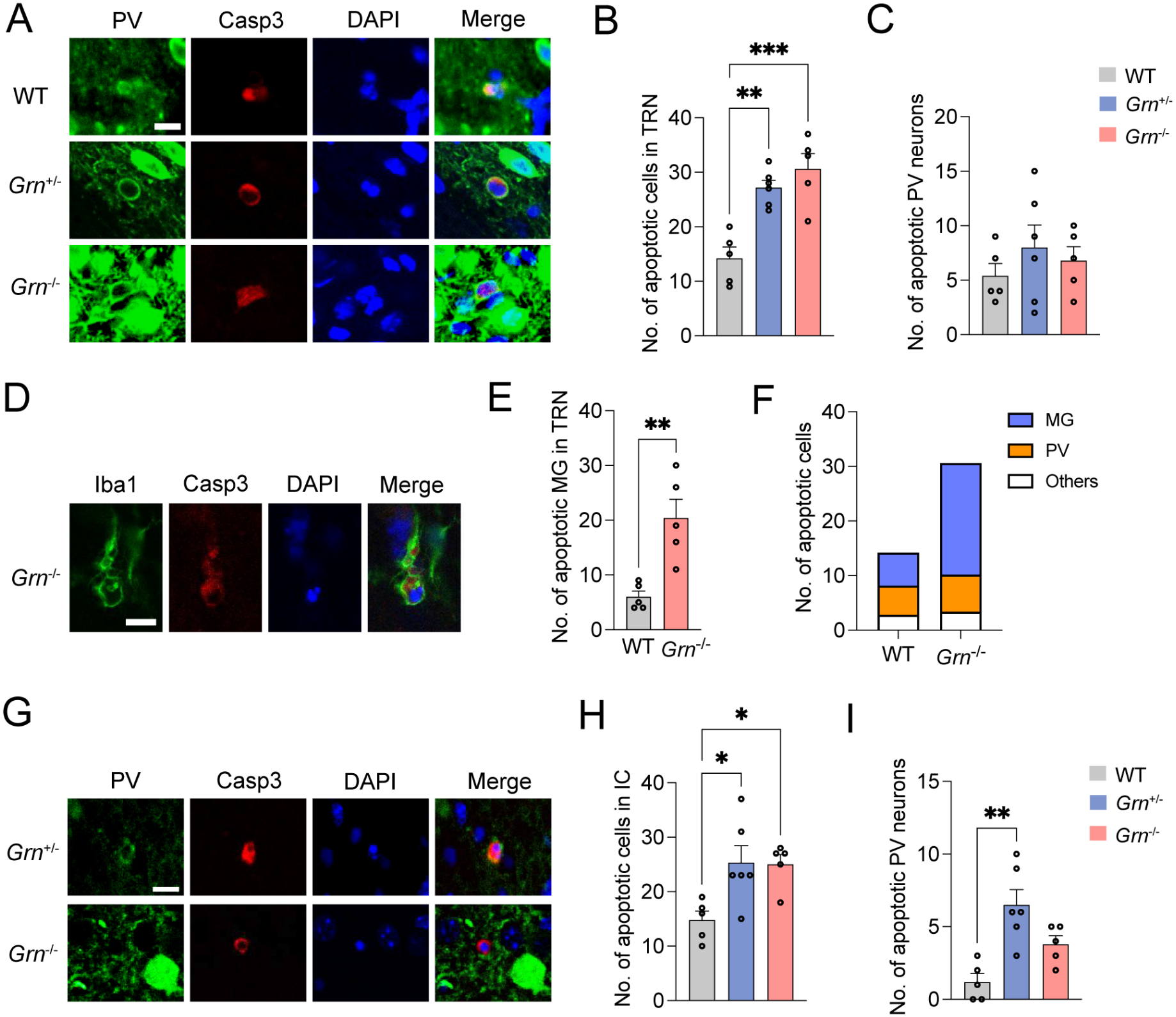
Progranulin deficiency increases apoptosis in the TRN at P14. (**A**) Representative confocal images of TRN sections from P14 mice immunostained for PV and cleaved caspase 3 (Casp3). Scale bar, 10 μm. (**B**) Quantification of the total number of apoptotic cells in the TRN of WT, *Grn*^+/-^, and *Grn*^-/-^ mice at P14. n=5-6 male mice per genotype; one-way ANOVA followed by Tukey’s multiple comparisons; ** p<0.01, *** p<0.001. (**C**) Quantification of apoptotic PV-positive neurons in the TRN at P14. No significant differences were detected among the three genotypes based on one-way ANOVA followed by Tukey’s multiple comparisons. n=5-6 male mice per genotype. (**D**) Representative confocal images of the TRN of a P14 *Grn*^-/-^ mouse immunostained for Iba1 and Casp3. Scale bar, 10 μm. (**E**) Quantification of apoptotic microglia in the TRN of WT and *Grn*^-/-^ mice at P14. n=5 male mice per genotype; unpaired t test; ** p<0.01. (**F**) Cellular composition of the apoptotic cell population in the TRN of WT and *Grn*^-/-^ mice at P14. (G) Representative confocal images showing immunostaining for PV and Casp3 in the IC of *Grn*^+/-^ and *Grn*^-/-^ mice at P14. Scale bar, 10 μm. (H) Number of apoptotic cells in the IC was increased in *Grn*^+/-^ and *Grn*^-/-^ mice at P14. n=5-6 male mice per genotype; one-way ANOVA followed by Tukey’s multiple comparisons; * p<0.05. (I) The number of apoptotic PV neurons was increased in the IC of *Grn*^+/-^ mice at P14. n=5-6 male mice per genotype; one-way ANOVA followed by Tukey’s multiple comparisons; ** p<0.01.

Because PV-positive neuron density was also reduced in the IC of male *Grn*^+/−^ and *Grn*^−/−^ mice, we next examined whether progranulin deficiency increased apoptosis in this region at P14 (Fig. 4G). The total number of apoptotic cells in the IC was increased in both *Grn*^+/−^ and *Grn*^−/−^ male mice compared with WT littermates (Fig. 4H). The number of apoptotic PV-positive neurons was significantly increased in *Grn*^+/−^ male mice, whereas a similar trend in *Grn*^−/−^ male mice did not reach statistical significance (Fig. 4I). Collectively, these findings suggest that progranulin supports the postnatal survival of microglia and PV-expressing neurons, in a brain region-dependent manner.

### Reduced PV expression and region-specific alterations in GABAergic neuron density in the TRN

Because PV expression increases during neuronal maturation and is regulated by neuronal activity (34, 35), a reduction in PV-positive neuron density alone cannot distinguish neuronal loss from decreased PV expression. We therefore used a genetic approach to label GABAergic neurons in the TRN by crossing the *Vgat*-IRES-Cre driver line with the Rosa-CAG-LSL-tdTomato (Ai9) reporter strain (Fig. 5A), taking advantage of the fact that TRN neurons are GABAergic and begin to express *Vgat* during embryonic development (36–38). Immunohistochemical analysis of adult TRN sections revealed that more than 97% of tdTomato-positive neurons expressed PV (SI Appendix Fig. S2A, B), consistent with a previous report that nearly all TRN neurons express PV(36). We next crossed *Grn*^+/−^;*Vgat*-IRES-Cre/+ mice with *Grn*^+/−^;Ai9/+ mice to genetically label GABAergic neurons in WT, *Grn*^+/−^, and *Grn*^−/−^ mice. Confocal images of tdTomato-positive neurons were acquired from different regions of the TRN, and density of positive neurons per area was quantified. At P21, the density of tdTomato-positive neurons in the TRN was significantly lower in*Grn*^−/−^ mice than in WT littermates by approximately 10% but was unchanged in *Grn*^+/−^ mice (Fig. 5B, E). In contrast, PV immunostaining revealed 40‒50% reduction in PV expression in the TRN of both *Grn*^+/−^ and *Grn*^−/−^ mice (Fig. 5C, E). Together, these findings suggest that the reduced density of PV-positive neurons in *Grn*^−/−^ mice reflects both a modest reduction in GABAergic neuron density and a substantial decrease in PV expression, whereas the phenotype in *Grn*^+/−^ mice is primarily attributable to decreased PV expression.

**Fig. 5.**
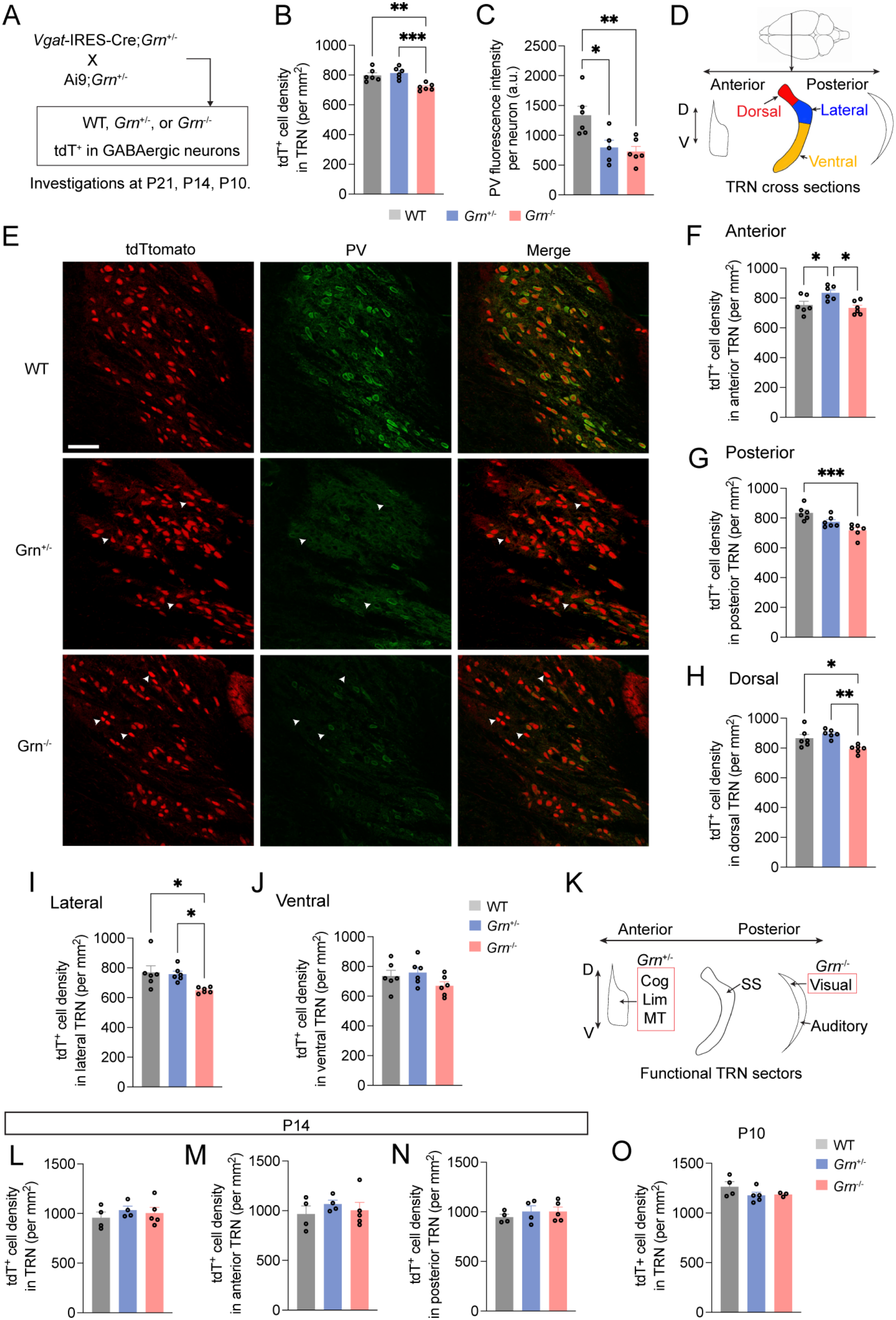
Reduced PV expression and region-specific alterations in GABAergic neuron density in the TRN. (**A**) Breeding scheme for generating WT, *Grn*^+/-^, and *Grn*^-/-^ mice expressing tdTomato (tdT) reporter in GABAergic neurons. (**B**) The density of tdT-positive neuron in the TRN was reduced in *Grn*^-/-^ mice compared with WT and *Grn*^+/-^ mice at P21. n=6 mice of both sexes per genotype; one-way ANOVA followed by Tukey’s multiple comparisons; ** p<0.01, *** p<0.001. (**C**) PV fluorescence intensity per neuron in the TRN was reduced in both *Grn*^+/-^ and *Grn*^-/-^ mice at P21. n=5-6 mice of both sexes per genotype; one-way ANOVA followed by Tukey’s multiple comparisons; * p<0.05, ** p<0.01. (**D**) Schematic illustrating the anatomical subdivisions of the TRN used to quantify tdTomato-positive neuron density. (**E**) Representative confocal images of the dorsal TRN showing tdTomato expression and PV immunoreactivity. White arrowheads indicate neurons with reduced PV immunoreactivity. Scale bar, 50 μm. (**F**) The density of tdT-positive neurons in the anterior TRN was increased in *Grn*^+/-^ mice compared with WT and *Grn*^-/-^ mice at P21. n=5-6 mice of both sexes per genotype; one-way ANOVA followed by Tukey’s multiple comparisons; * p<0.05. (**G**) The density of tdT-positive neurons in the posterior TRN was reduced in *Grn*^-/-^ mice compared with WT and *Grn^+/-^* mice at P21. n=5-6 mice of both sexes per genotype; one-way ANOVA followed by Tukey’s multiple comparisons; *** p<0.0001. (**H-J**) Quantification of tdT-positive neuron density in the dorsal (H), lateral (I), and ventral (J) TRN. For (F-J), n=6 mice of both sexes per genotype; one-way ANOVA followed by Tukey’s multiple comparisons; * p<0.05, ** p<0.01. (**K**) Schematic mapping of anatomical subregions exhibiting altered tdT-positive neuron density (highlighted in red) onto functional sectors of the TRN in *Grn*^+/-^ and *Grn*^-/-^ mice. Cog: cognitive; Lim: limbic; MT: motor; SS: somatosensory. (**L-N**) No significant differences in tdT-positive neuron density were detected among the three genotypes in the entire TRN (L), anterior TRN (M), or posterior TRN (N) at P14 based on one-way ANOVA. n=4-5 mice of both sexes per genotype. (**O**) No significant differences in tdT-positive neuron density were detected among the three genotypes in the TRN at P10. One-way ANOVA; n=3-4 mice of both sexes per genotype.

TRN neurons provide inhibitory input to distinct thalamic nuclei and regulate the flow of sensorimotor and limbic information through thalamocortical circuits. Based on their topographical connectivity, anatomical localization, and functional roles, TRN neurons are organized into distinct sectors (39, 40). To determine whether progranulin deficiency differentially affects GABAergic neuron density across the TRN, we quantified tdTomato-positive neuron density in anatomical subregions along the anterior-posterior (A-P) and dorsal-ventral (D-V) axes (Fig. 5D). In the anterior TRN, tdTomato-positive neuron density was significantly higher in *Grn*^+/−^ mice than in either WT or *Grn*^−/−^ mice (Fig. 5F). In contrast, neuron density in the posterior TRN was reduced in *Grn*^-/-^ mice but unchanged in *Grn*^+/−^ mice (Fig. 5G). Along the D-V axis, tdTomato-positive neuron density was reduced in the dorsal and lateral TRN of *Grn*^−/−^ mice but not in the ventral TRN of *Grn*^−/−^ mice, whereas no significant alterations were detected in any of these subregions in *Grn*^+/-^ mice (Fig. 5H-J). Thus, reduction in GABAergic neuron density in *Grn*^−/−^ mice were localized to posterior, dorsal and lateral TRN subregions, which encompass the visual sector and part of the somatosensory sector. By contrast, increased GABAergic neuron density in *Grn*^+/−^ mice was observed in the anterior TRN, which encompasses the limbic/cognitive and motor sectors (40–44) (Fig. 5K).

To determine the developmental onset of these alterations, we quantified tdTomato-positive neuron density at P10 and P14. The overall density of tdTomato-positive neurons was comparable among WT, *Grn*^+/−^, and *Grn*^−/−^ mice at both ages (Fig. 5L, O). Furthermore, no significant differences in tdTomato-positive neuron density were detected among the three genotypes in either the anterior or posterior TRN at P14 (Fig. 5M, N). Together with our observations at P21, these findings suggest that region-specific alterations in TRN GABAergic neuron density emerge between the second and third postnatal weeks, coinciding with a period of substantial developmental upregulation of PV expression.

### Progranulin deficiency differentially affects TRN neuronal subtypes

In addition to their distinct connectivity patterns and topographical organization, TRN neurons are distinguished by their neurochemical profiles. Whereas PV is expressed in nearly all the TRN neurons (SI Appendix Fig. S2A, B), somatostatin (SST) and calbindin (CB) are expressed in distinct but partially overlapping subpopulations (SI Appendix Fig. S2C-E). In the somatosensory sector of the TRN, SST^+^ and CB^+^ neurons occupy different anatomical zones, innervate distinct thalamic nuclei, and exhibit distinct electrophysiological properties (24, 45). We found that the proportion of SST^+^ neurons in the TRN progressively declined with development. In WT mice, SST^+^ neurons accounted for more than 60% of TRN neurons at P10 and P14, approximately 50% at P21, and approximately 30% by 2 months of age (Fig. 6C, P, and R; SI Appendix Fig. S2D), consistent with a previous report (24). At P21, *Grn*^+/−^ mice exhibited both a higher density of SST^+^ neurons and a greater proportion of SST^+^ neuron among tdTomato-positive neurons than WT littermates (Fig. 6A-C), suggesting altered subtype specification or maturation. In *Grn*^−/−^ mice, SST-positive neuron density was unchanged, whereas the proportion of SST-positive neurons was increased compared with WT mice (Fig. 6A-C). This observation suggests that the reduction in overall tdTomato-positive neuron density in *Grn*^−/−^ mice reflects a reduction in SST-negative neuron density. SST expression levels were comparable among the three genotypes (Fig. 6A, D). Together, these findings suggest that progranulin deficiency differentially affects SST-positive and SST-negative TRN neuronal populations at P21.

**Fig. 6.**
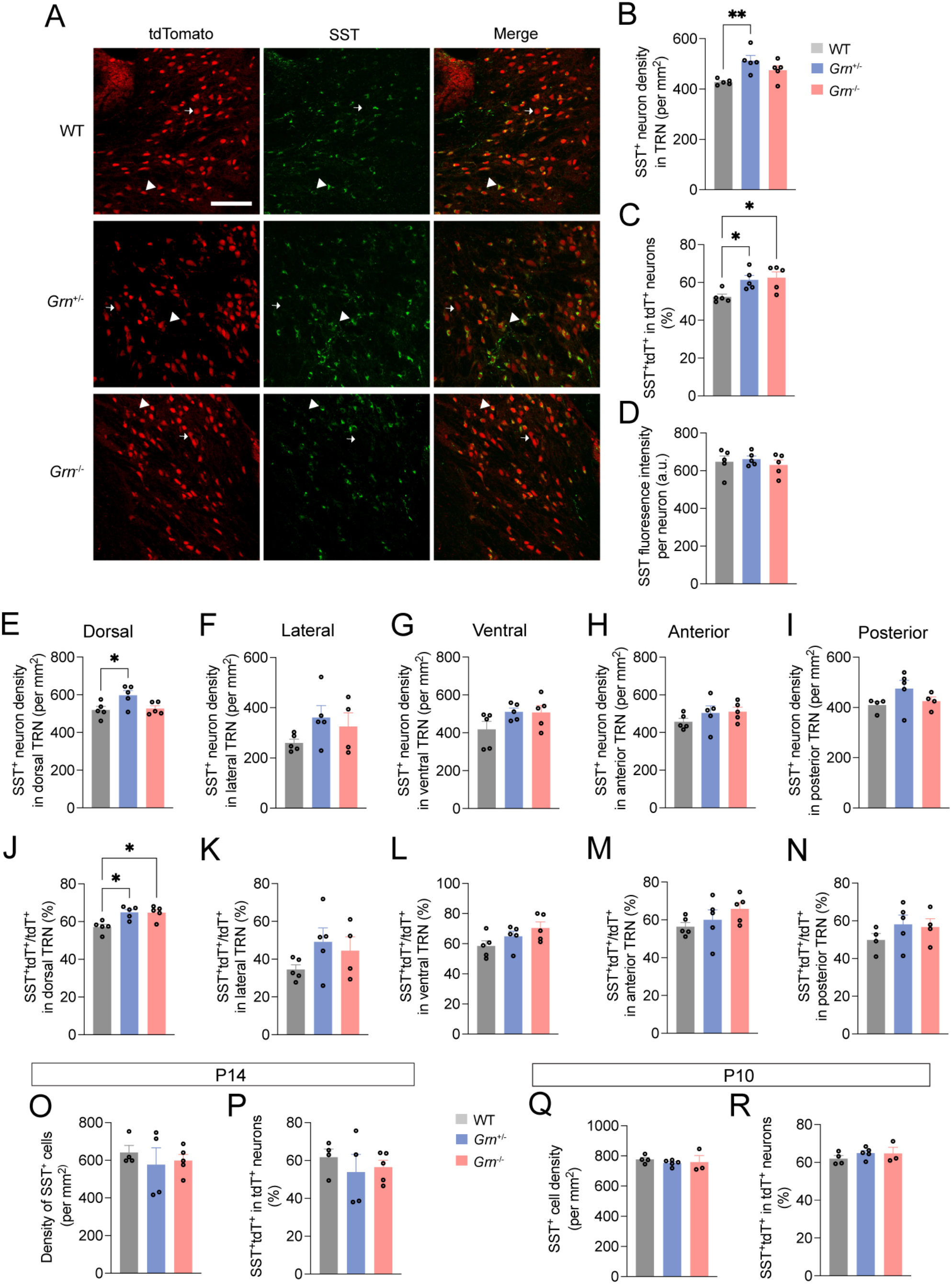
Progranulin deficiency alters the developmental and regional distribution of SST-expressing neurons in the TRN. (**A**) Representative confocal images of dorsal TRN showing tdTomato expression and SST immunoreactivity at P21. Arrows and arrowheads indicate SST-negative and SST-positive neurons, respectively. Scale bar, 80 μm. (**B** and **C**) Density (B) and percentage (C) of SST-positive neurons among tdTomato-positive neurons in the TRN at P21. (**D**) SST fluorescence intensity per neuron in the TRN at P21. (**E-N**) Density (E-I) and percentage (J-N) of SST-positive neurons in the dorsal (E and J), lateral (F and K), ventral (G and L), anterior (H and M), and posterior (I and N) TRN at P21. For B-N, n=5 mice of both sexes per genotype; one-way ANOVA followed by Tukey’s multiple comparisons; * p<0.05, ** p<0.01. (**O** and **P**) Density (O) and percentage (P) of SST-positive neurons in the TRN at P14. n=4-5 mice of both sexes per genotype; one-way ANOVA, not significant. (**Q** and **R**) Density (Q) and percentage (R) of SST-positive neurons in the TRN at P10. n=3-4 mice of both sexes per genotype; one-way ANOVA, not significant.

To determine whether alterations in density and proportion of SST-positive neurons were localized to specific TRN subregions, we quantified both parameters across the anatomical subdivisions described above. In the dorsal TRN, SST-positive neuron density was increased in *Grn*^+/-^ mice, whereas the proportion of SST-positive neurons was increased in both *Grn*^+/−^ and *Grn*^−/−^ mice compared with WT littermates (Fig. 6E, J). In contrast, neither the density nor the proportion of SST-positive neurons differed significantly between either mutant genotype and WT mice in the lateral, ventral, anterior, or posterior TRN (Fig. 6F-I, K-N). At P10 and P14, the overall density and proportion of SST-positive neurons in the TRN were comparable among the three genotypes (Fig. 6O-R). These findings suggest that progranulin deficiency alters the neurochemical composition of TRN neuronal populations between P14 and P21, coinciding with the developmental period during which the proportion of SST-positive neurons normally declines and PV expression increases substantially.

### Early PV neuron deficits are associated with behavioral abnormalities relevant to FTD

As PV-expressing neurons constitute a major class of inhibitory neurons, reductions in their density or PV expression could compromise circuit inhibition and contribute to behavioral abnormalities. We first assessed seizure susceptibility by gradually infusing flurothyl, a GABA_A_ receptor antagonist, into a chamber containing a P22‒P24 mouse and recording the latency to the first myoclonic seizure (46). Both *Grn*^+/−^ and *Grn*^−/−^ mice exhibited significantly shorter latencies to the first myoclonic seizure than WT littermates (Fig. 7A), indicating increased susceptibility to convulsant-induced seizures. This phenotype was observed in both male and female mice of both mutant genotypes (Fig. 7B, C). Thus, deficits in PV-expressing neurons in juvenile *Grn*^+/−^ and *Grn*^−/−^ mice are associated with increased seizure susceptibility, consistent with enhanced circuit excitability.

**Fig. 7.**
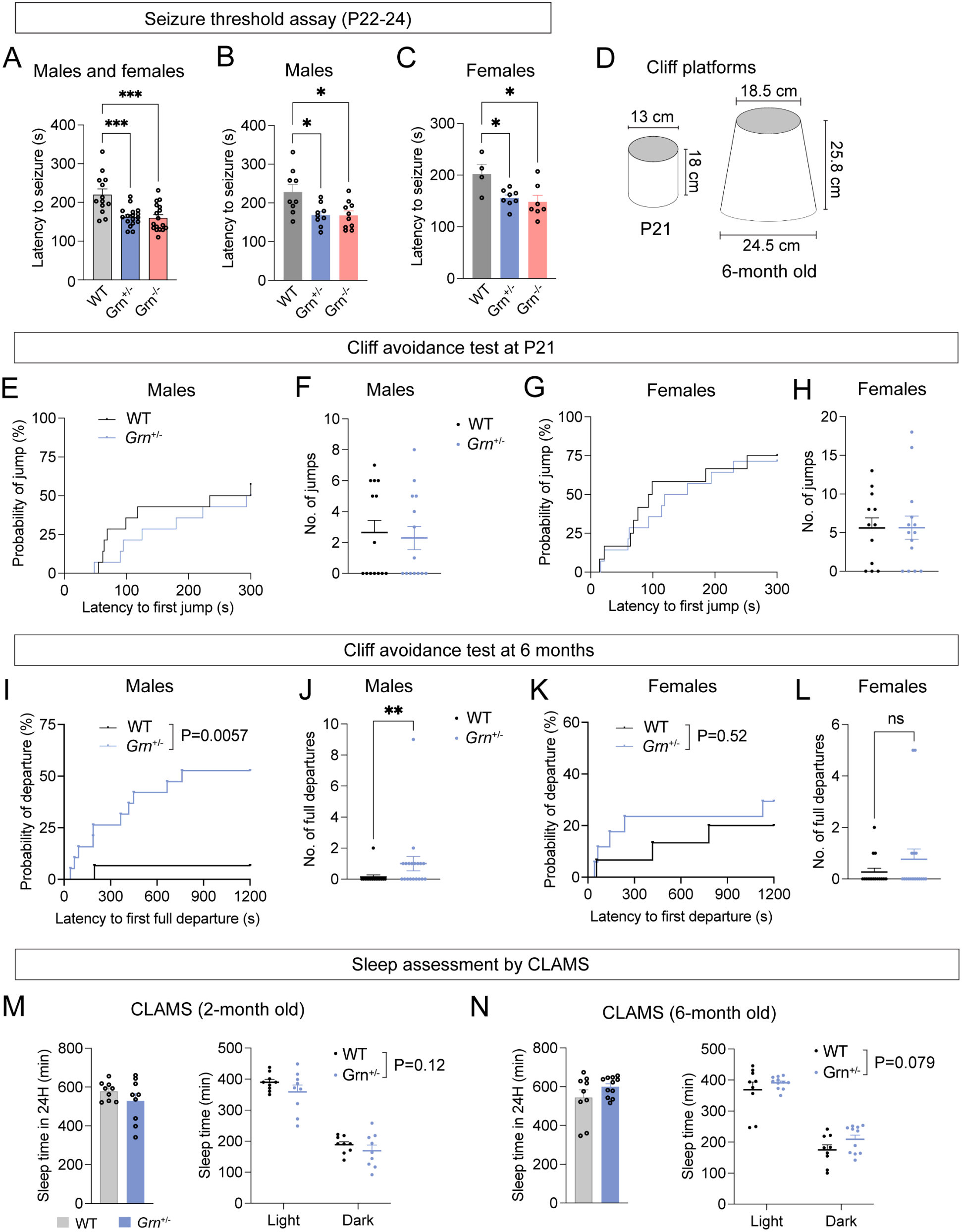
PV neuron deficits are associated with behavioral abnormalities relevant to FTD. (**A**) Latency to the first myoclonic seizure induced by flurothyl in P22‒P24 mice. Data from male and female mice were pooled for each genotype. n=13 mice for WT and 17 mice each for *Grn*^+/-^ and *Grn*^-/-^. (**B** and **C**) Latency to the first myoclonic seizure in male (B) and female (C) mice. n=9‒10 male mice and 4‒8 female mice per genotype. For A‒C, one-way ANOVA followed by Tukey’s multiple comparisons test; * p<0.05, *** p<0.001. (**D**) Schematic illustrating the dimensions of the platforms used in the cliff avoidance test at P21 and 6 months of age. (**E‒H**) Cliff avoidance test at P21. Cumulative probability of jumping from the platform in male (E) and female (G) mice and number of jumps in male (F) and female (H) mice during the 5-min test. n=14 male mice and 12‒ 14 female mice per genotype. Log-rank test for E and G; Mann-Whitney test for F and H; not significant. (**I‒L**) Cliff avoidance test at 6 months of age. Cumulative probability of departing from the platform in male (I) and female (K) mice and number of complete departures in male (J) and female (L) mice during the 20-min test. n=15-19 male mice and 15-17 female mice per genotype. Log-rank test for I and K; Mann-Whitney test for J and L; ** p<0.01; ns, not significant. (**M** and **N**) Sleep duration estimated using CLAMS over a 24-h period (left) and during the 12-h light and dark phases (right) at 2 months (M) and 6 months of age (N). n=9-10 female mice per genotype for M and 9-11 female mice per genotype for N. Unpaired t test for comparisons of total sleep duration over 24 h (left) and two-way ANOVA for analysis of sleep duration during the light and dark phases (right).

Reduced PV expression and altered neuronal subtype composition in the TRN of *Grn*^+/−^ mice could compromise thalamic inhibition and disrupt thalamocortical communication. Behavioral disinhibition is a hallmark of behavioral variant FTD (47), but whether this behavioral abnormality occurs in *Grn*^+/−^ mice modeling progranulin haploinsufficiency remains unclear. We therefore performed the cliff avoidance test to assess impulsivity and risk-taking behavior in WT and *Grn*^+/−^ mice (Fig. 7D). At P21, both male and female *Grn*^+/−^ mice performed similarly to their age- and sex-matched WT littermates (Fig. 7E–H). At 6 months of age, male *Grn*^+/−^ mice exhibited a significantly higher probability of departing from the elevated platform during the 20-min test than WT males (Fig. 7I), whereas no significant difference was detected between female *Grn*^+/−^ and WT mice (Fig. 7K). To evaluate the effects of genotype, sex, and their interaction on the latency to the first departure, we performed Cox proportional hazards regression. No significant genotype-by-sex interaction was detected (hazard ratio [HR] = 0.16, 95% CI [0.007, 1.578]). However, there was a significant effect of genotype (HR = 3.787, 95% CI [1.37, 13.30]), with *Grn*^+/−^ mice exhibiting a higher hazard of platform departure than WT mice, whereas the effect of sex was not significant (HR = 0.7297, 95% CI [0.28, 1.81]).

Furthermore, male *Grn*^+/−^ mice exhibited significantly more platform departures during the 20-min test than WT males (Fig. 7J), whereas the number of departures did not differ significantly between female *Grn*^+/−^ and WT mice (Fig. 7L). Poisson regression revealed no significant genotype-by-sex interaction (95% CI [−3.042, 0.8184], likelihood ratio χ² = 1.11, *P* = 0.2916). A significant effect of genotype was detected, with *Grn*^+/−^ mice exhibiting a 4.43-fold higher expected number of departures than WT mice (95% CI for the regression coefficient [0.6884, 2.465], likelihood ratio χ² = 15.02, *P* = 0.0001), whereas the effect of sex was not significant (95% CI [−0.7700, 0.5201], likelihood ratio χ² = 0.1306, *P* = 0.7178). Together, these findings indicate that *Grn*^+/−^ mice exhibit increased impulsivity-like behavior at 6 months of age.

TRN neurons play a critical role in the generation of sleep spindles and the regulation of sleep. Sleep and circadian disturbances, including excessive daytime sleepiness and difficulty sleeping, have been reported in patients with FTD (48, 49), Whether *Grn*^+/−^ mice exhibiting TRN neuronal deficits recapitulate these abnormalities remains unclear. We therefore used the Comprehensive Lab Animal Monitoring System (CLAMS) to monitor home-cage activity and estimate sleep duration. Previous studies have reported 92% agreement between inactivity-based sleep classification and electroencephalographic/electromyographic (EEG/EMG) measurements and have used this approach to characterize sleep in mouse models of neurological disorders (50, 51). At 2 months of age, estimated sleep duration did not differ significantly between WT and *Grn*^+/−^ female mice over a 24-h period or during either the 12-h light or dark phase (Fig. 7M). At 6 months of age, *Grn*^+/−^ female mice exhibited a non-significant trend toward increased estimated sleep duration during both the light and dark phases, with no significant difference in total sleep duration over 24 h (Fig. 7M).

Together, these findings reveal behavioral abnormalities in *Grn*^+/−^ mice that emerge at distinct developmental stages. Deficits in PV-expressing inhibitory neurons during juvenile development are associated with increased susceptibility to flurothyl-induced seizures, whereas increased impulsivity-like behavior becomes apparent by 6 months of age. Notably, behavioral disinhibition, a characteristic feature of behavioral variant FTD, emerges months after the onset of TRN neuronal abnormalities in *Grn*^+/−^ mice. These observations raise the possibility that early deficits in the maturation of inhibitory neurons contribute to the subsequent development of behavioral abnormalities associated with progranulin haploinsufficiency.

## DISCUSSION

Heterozygous loss-of-function mutations in the *GRN* gene cause progranulin haploinsufficiency and FTD-GRN, which is characterized by selective neurodegeneration in the frontal and temporal lobes, cytoplasmic TDP-43 aggregates, gliosis, and behavioral abnormalities (9). However, studies of *Grn*^+/−^ mice, a mouse model of progranulin haploinsufficiency, have not revealed overt neuropathological alterations characteristic of FTD-GRN, although impaired sociability has been reported at 6 months of age (19). The emergence of behavioral abnormalities in the absence of overt neurodegeneration suggests that previously unidentified cellular and circuit alterations may contribute to behavioral dysfunction in these mice. In the present study, we demonstrate that progranulin deficiency disrupts the postnatal development of PV-expressing inhibitory neurons in a region-specific manner, potentially contributing to the pathogenesis of FTD-GRN. We also identify previously unrecognized behavioral phenotypes in *Grn*^+/−^ mice, including increased seizure susceptibility during juvenile development and increased impulsivity-like behavior in adulthood.

Progranulin is a secreted protein that promotes neuronal survival and neurite outgrowth in neuronal cultures (52, 53). We previously reported that progranulin overexpression in *Fmr1*^−/y^ mice rescued the reduction in PV-positive neuron density and prevented audiogenic seizures (22). Here, we further demonstrate that progranulin deficiency reduces the density of PV-positive neurons in several brain regions, including the TRN, AC, and IC, in both *Grn*^+/−^ and *Grn*^−/−^ mice. Our findings suggest that progranulin supports the postnatal survival of PV neurons in a region-dependent manner. Specifically, *Grn*^+/−^ mice exhibited an increased number of apoptotic PV-positive neurons in the IC at P14 and *Grn*^−/−^ mice exhibited reduced density of genetically labeled GABAergic neurons in the TRN at P21. Importantly, the reduction in PV-positive neuron density in the TRN of *Grn*^+/−^ mice occurred without a detectable reduction in overall GABAergic neuron density, indicating that progranulin deficiency can compromise the molecular phenotype of inhibitory neurons independently of overt neuronal loss.

Our findings further suggest that progranulin plays an important role in the postnatal maturation of PV neurons. PV expression normally increases during neuronal maturation and is regulated by neuronal activity (34). However, PV expression in TRN neurons was reduced by approximately 50% in both *Grn*^+/−^ and *Grn*^−/−^ mice at P21. This reduction was accompanied by an increased proportion of SST-positive neurons, suggesting that progranulin deficiency disrupts the normal developmental remodeling of neurochemical profiles in TRN neurons. As PV is a slow-kinetic Ca^2+^ buffer, its downregulation could alter intracellular Ca^2+^ dynamics, neuronal firing properties, and synaptic transmission, thereby affecting circuit function and behavior (54). Indeed, *Pvalb*^−/−^ and *Pvalb*^+/−^ mice exhibit similar impairments in social interaction and communication during juvenile development, suggesting that PV haploinsufficiency is sufficient to compromise social behavior (20, 55). Furthermore, TRN neurons in *Pvalb*^−/−^ mice exhibit a shift from long-duration to medium-duration burst firing, accompanied by increased localization of Ca_V_3.2 channels to the somatic plasma membrane. These channels mediate low-threshold Ca^2+^ spikes that underlie burst firing in TRN neurons (56). PV depletion also increases seizure susceptibility (57). Given the critical roles of PV-expressing inhibitory neurons in shaping circuit maturation and maintaining excitation–inhibition balance (58, 59), the marked reduction in PV expression and/or PV-positive neuron density during postnatal development may represent an early pathogenic alteration contributing to circuit dysfunction in both NCL11 and FTD-GRN.

The increased proportion of SST-positive neurons in the TRN provides further evidence that progranulin deficiency disrupts the postnatal maturation of inhibitory neurons. During normal postnatal development, the proportion of SST-positive TRN neurons progressively declines (24), whereas PV expression increases substantially (34). The persistence of a higher proportion of SST-positive neurons, together with reduced PV expression in *Grn*^+/−^ mice at P21, suggests that progranulin haploinsufficiency interferes with the normal developmental remodeling of neurochemical profiles in TRN neurons. Given the distinct connectivity patterns and electrophysiological properties of SST- and CB-expressing TRN neurons, alterations in neuronal subtype composition may have functional consequences for the processing of information in thalamocortical circuits. Future studies will be required to determine whether these alterations reflect impaired developmental regulation of neurochemical identity or differential survival of TRN neuronal subpopulations.

A notable feature of the neuronal abnormalities identified in this study is their anatomical selectivity. Reductions in PV-positive neuron density were restricted to specific brain regions, and alterations in GABAergic neuron density and neurochemical composition were localized to specific TRN subregions. These findings are particularly relevant to the emerging evidence implicating thalamocortical dysfunction in FTD-GRN. Functional MRI studies of presymptomatic *GRN* mutation carriers have revealed thalamocortical hyperconnectivity, whereas postmortem analyses of brain tissues from patients with FTD-GRN have identified a loss of cortical PV neurons and thalamic inhibitory neurons (15, 17). The TRN occupies a strategic position in thalamocortical circuits, providing inhibitory control over thalamic activity and regulating sensorimotor gating, executive function, attention, and sleep (29). Executive dysfunction, impaired attentional control, and sleep disturbances have been documented in *GRN* mutation carriers at presymptomatic or symptomatic stages (15, 60, 61). Our findings raise the possibility that early abnormalities in TRN inhibitory neurons compromise the regulation of thalamocortical activity, rendering these circuits vulnerable to progressive dysfunction and contributing to the emergence of clinical symptoms.

The subregional alterations in TRN neuronal density may also have important functional implications. In *Grn*^+/−^ mice, increased GABAergic neuron density was observed in the anterior TRN, which encompasses sectors associated with limbic, cognitive, and motor functions. Neurons in the limbic and cognitive sectors of the TRN provide inhibitory input to the mediodorsal (MD), anterodorsal, and anteroventral thalamic nuclei, which participate in higher-order cognitive and executive functions. Previous electrophysiological studies of 6.5-month-old *Grn*^+/−^ mice revealed reduced neuronal activity in the MD thalamus and impaired signal transmission along the MD–medial prefrontal cortex (mPFC) pathway (18). Given the important role of the MD–mPFC circuit in executive function, it will be important to determine whether altered inhibitory input from the TRN contributes to MD dysfunction and the subsequent emergence of executive and behavioral abnormalities associated with progranulin haploinsufficiency.

Consistent with the potential functional consequences of early PV neuron deficits, we found that *Grn*^+/−^ mice exhibited increased susceptibility to flurothyl-induced seizures during juvenile development and increased impulsivity-like behavior at 6 months of age. The latter phenotype is particularly relevant to FTD, as behavioral disinhibition is a hallmark of behavioral variant FTD. Notably, increased impulsivity-like behavior was not detected at P21, when substantial reductions in PV expression and alterations in TRN neuronal composition were already evident. This temporal dissociation suggests that early abnormalities in inhibitory neuron development may establish a circuit vulnerability that precedes and potentially contributes to the emergence of behavioral dysfunction in adulthood. Although the present study does not establish a causal relationship between TRN neuronal abnormalities and these behavioral phenotypes, our findings provide a foundation for investigating how early deficits in inhibitory circuit maturation contribute to the progressive development of FTD-GRN.

Together, our study identifies region-specific abnormalities in the postnatal development of PV-expressing inhibitory neurons as previously unrecognized early alterations associated with progranulin deficiency. These findings suggest that the pathogenesis of FTD-GRN may involve not only progressive neurodegeneration in adulthood but also abnormalities in inhibitory circuit development that establish a vulnerability to subsequent network dysfunction. Determining whether restoration of progranulin levels or correction of inhibitory neuron deficits during postnatal development prevents behavioral dysfunction later in life will provide important insights into the pathogenic mechanisms of FTD-GRN and may reveal opportunities for early therapeutic intervention.

## MATERIALS AND METHODS

### Animals

Mouse strains *Grn*^−/−^ (strain #: 013175), *Vgat*-IRES-Cre (strain #: 028862), Ai9 (strain #: 007909), *Pvalb*-tdTomato (strain #: 027395), and C57BL/6J (strain #: 000664) were obtained from the Jackson Laboratory and maintained on the C57BL/6J genetic background. *Grn*^+/−^ male and female mice were crossed to generate WT, *Grn*^+/−^, and *Grn*^−/−^ mice. *Vgat*-IRES-Cre/+ males were crossed with *Grn*^+/−^ females to produce *Vgat*-IRES-Cre/+;*Grn*^+/−^ mice. Ai9 males were bred with *Grn*^+/−^ females to produce Ai9/+;*Grn*^+/−^ mice. *Vgat*-IRES-Cre/+;*Grn*^+/−^ mice were bred with Ai9/+;*Grn*^+/−^ mice to generate *Vgat*-IRES-Cre/+;Ai9/+;WT, *Vgat*-IRES-Cre/+;Ai9/+;*Grn*^+/−^, and *Vgat*-IRES-Cre/+;Ai9/+;*Grn*^+/−^ mice. All mice were maintained in a standard mouse holding room with a 12-hour light-dark cycle and had *ad libitum* access to food and water. All animal procedures were approved by the University of Florida Institutional Animal Care and Use Committee and conducted in accordance with NIH guidelines.

### Immunohistochemistry

Mice were transcardially perfused with ice-cold PBS followed by 4% paraformaldehyde (PFA) in PBS. Brains were collected and postfixed in 4% PFA at 4°C for 6-24 hours, depending on the primary antibodies used. After fixation, brains were transferred to 30% sucrose in PBS and were kept at 4°C for more than 48 hours until brains sank to the bottom of the buffer. Brains were sectioned at a thickness of 40 μm using a Leica microtome SM2010R. Sections were stored at - 20°C in anti-freezing solution containing ethyleneglycol / glycerol / H_2_O /10x PBS (3:3:3:1) until immunohistochemistry.

For 3,3′-diaminobenzidine (DAB) immunostaining, sections were washed with TBS and quenched with 10% methanol and 3% H_2_O_2_ in TBS for 18 min. After washing with TBS, the sections were blocked in TBS containing 0.4% Triton X-100, 1% glycine, 1% BSA, and 10% normal horse serum for 2 h. Primary antibodies against parvalbumin (Millipore Sigma, P3088, 1:2000) were diluted in blocking buffer and incubated with sections at 4°C overnight. Sections were incubated with biotinylated secondary goat anti-mouse (Vector, BP-9200-50, 1:200) antibodies for 1 h at room temperature. The VECTASTAIN Elite ABC Kit (PK-6100) were used for ABC reactions following the manufactory’s protocols. Briefly, buffer A and B were diluted at 1:300 in blocking buffer and mixed for 25 min at room temperature, followed by incubation with sections for 60 min at room temperature. After wash with TBS and 100 mM Tris-HCl (pH7.5), sections were developed with 0.05% DAB and 0.003% H_2_O_2_ in 100 mM Tris-HCl (pH7.5) for 3-5 min. After transferring onto Superfrost plus slides, sections were dehydrated by sequential incubation in 70% ethanol (5 min), 95% ethanol (5 min), 100% ethanol (twice, 5 min each), and xylene (twice, 10 min each), and coverslipped with DPX Mountant.

For fluorescence immunostaining, brain sections were washed in PBS, and then blocked in PBS with 10% normal horse serum and 0.3% Triton X-100 for 2 hours. After that, sections were incubated overnight at 4°C with primary antibodies diluted in PBS containing 1% normal horse serum and 0.3% Trion X-100. Primary antibodies against parvalbumin (Millipore Sigma, P3088, 1:2000), cleaved caspase-3 (Cell Signaling, #9661, 1;400), Iba1 (Synaptic System, 234 308, 1:500), somatostatin (Santa Cruz, sc-55565, 1:300), and calbindin (Clone D1I4Q, Cell signaling, #13176, 1:500) were used. After primary antibodies were removed, sections were washed using PBS, followed by incubation at room temperature for 1.5 hour with secondary antibodies diluted in the same diluent as primary antibodies. Secondary antibodies were purchased from Jackson ImmunoResarch: Alexa Fluro 488 donkey anti-guinea pig (#706-545-148), Alexa Fluro 594 donkey anti-rabbit (#711-585-152), Alexa Fluro 488 donkey anti-rabbit (#711-545-152), Alexa Fluro 488 donkey anti-mouse (#715-005-150), and Alexa Fluro 647 donkey anti-rabbit (#711-605-152). Sections were then stained with DAPI (2.5 μg/ml) in PBS for 5 min. They were then mounted onto Superfrost plus slides with Fluoro Gel mounting medium (Electron microscope science, 17985-10).

### Stereological quantification of PV-positive neuron density

Immunohistochemistry for PV was performed on coronal brain sections using 3,3′-diaminobenzidine (DAB) as a chromogenic substrate for horseradish peroxidase. Every fourth section from P10 and P14 mice and every sixth section from P22 and P60 mice were used stereological analysis. The density of PV-positive neurons in various brain regions was quantified using the optical fractionator method implemented in Stereo Investigator software (MBF Bioscience). To estimate the volume of the TRN, the cross-sectional area of the TRN was measured in each sampled section using Stereo Investigator. The TRN volume fin one hemisphere was estimated by multiplying the mean cross-sectional area by the number of sampled sections and the distance between consecutive sampled sections.

### Quantification of apoptotic cells

Every third coronal section through the TRN and every second coronal section through the IC from P14 male mice were collected for immunostaining with antibodies against PV and cleaved caspase-3 (Casp3). All sampled sections were examined using a 40x objective on a Nikon C2 confocal microscope to quantify the total number of apoptotic cells (Casp3-positive) and apoptotic PV neurons (PV- and Casp3-double positive). To quantify apoptotic microglia, every third section through the TRN from the same mice was immunostained with antibodies against Iba1 and Casp3. Cells double-positive for Iba1 and Casp3 were counted using a 40x objective on the same confocal microscope.

### Quantification of GABAergic neuron density, PV and SST expression in the TRN

Every forth section through the TRN from Vgat-IRES-Cre/+;Ai9/+ mice at P21 was collected for immunostaining with antibodies against PV. For every section, 3 images were randomly acquired under a 40x objective, in the dorsal, lateral, and ventral TRN, either on the right or left side. For each image, tdTomato^+^ neurons were counted and their density calculated. To quantify the PV immunofluorescence intensity, TRN neurons were randomly selected on the tdTomato channel, and the PV immunofluorescence intensity in a neuron was quantified. 20-25 neurons were assessed for each mouse and the intensity average was calculated. To quantify the density and percentage of SST^+^ neurons and the intensity of SST immunofluorescence, SST immunostaining was performed on every forth section through the TRN. Three images were taken on every section, and tdTomato^+^ and SST^+^ neurons were counted. SST^+^ neuron density and the percentage of SST^+^ cells among tdTomato^+^ neurons were calculated. 20-25 neurons per mouse were randomly selected for quantification of SST immunofluorescence intensity. As only a fraction of TRN neurons express SST, only SST^+^ neurons were included for quantification of SST expression. Every third section through the TRN from Vgat-IRES-Cre;Ai9 mice at P10 and P14 were used for immunostaining with antibodies against SST. Densities of tdTomato^+^ and SST^+^ neurons were quantified using the same method. Both males and females were used in these quantifications.

### Behavioral tests

#### Assessment of flurothyl-induced seizure threshold

Mice at P22-24 were individually placed in a glass cylinder chamber with a volume of 2.84 liters. 10% flurothyl (Sigma, 287571) in ethanol was infused at the speed of 100 μl/min by a pump (NE-300 Just Infusion Syringe Pump) onto a tissue paper attached to the top of the sealed chamber. Mouse behavior was carefully observed and latency to the first myoclonic seizure was recorded. Experiments ended after the first myoclonic seizure or 10 minutes after flurothyl infusion, whichever was earlier. Both males and females were used in this experiment.

#### Quantification of sleep time

WT, *Grn*^+/−^, and *Grn*^−/−^ female mice at 2 and 6 months of age were used for this assessment. At approximately Zeitgeber time 16 ((ZT16) on Day 1, mice were transferred to a room hosting the Comprehensive Lab Animal Monitoring System (CLAMS, Columbus Instruments) in the UF Scripps Metabolic Core and single-housed in CLAMS cages.

CLAMS recorded each mouse’s home-cage activities continuously and summarized in 1-minute bins. The activities included Xtot (total movement along the X-axis including fine movements and locomotor activity), Xamb (locomotor activity along the X-axis), and Ztot (movement along the Z-axis). A mouse was considered asleep during any minute when Xtot was zero. Mice were allowed to habituate for 32 hours during Day 1 and Day 2. Activity data collected on Day 3 were used to quantify sleep time. For each mouse, minutes with an Xtot value of zero were summed over 24 hours and during the 12-hour light or dark cycle.

#### Cliff avoidance test

The cliff avoidance test was performed in the UF Scripps Mouse Behavior Core. Mice at P21 and 6 months of age were used for the test. Mice were transported to a quiet room at least 30 min before test for habituation. For P21 mice, an inverted 2-liter beaker [13 cm (D, top) x 13 cm (D, bottom) x 18 cm (H)] was placed inside a 43 cm x 43 cm open field (Fig. 7D). Overhead and surrounding white light provided 400 lux at the platform surface. Testing started as soon as individual mouse was placed onto the platform. Within the 5-min test, a mouse was placed back to the platform every time it jumped onto the floor. The latency to the first jump and total number of jumps for each mouse were recorded. For 6-month-old mice, an inverted silver waste basket [18.5 cm (D, top) x 24.5 cm (D, bottom) x 25.8 cm (H)] was placed inside the same open field, and light measured 690 lux at the platform surface (Fig. 7D). A test started when a mouse was placed onto the platform. A full departure was defined as the mouse climbing down the wall of the waste basket and completely landing on the floor of the open field. Within the 20-min test, the mouse was put back to the platform after every departure. Latency to the first departure and total number of departures for each mouse were recorded.

## ACKNOWLEDGMENTS

We thank Dr. Melissa Kazantzis at the UF Scripps Metabolic Core for assistance in sleep assessment using CLAMS. This work was supported by grants from the National Institutes of Health, United States to B.X. (R01 MH125187, R01 DK134650, and R01 NS141790).

## AUTHOR CONTRIBUTIONS

HL, RB, and BX designed research; HL and RB performed experiments and analyzed data; HL and AFB designed behavioral tests; HL and BX wrote the paper; and all authors edited the paper.

## DECLARATION OF INTERESTS

The authors declare no competing interests.

### Declaration of generative AI and AI-assisted technologies in the manuscript preparation process

During the preparation of this manuscript, the authors used ChatGPT to improve the clarity and readability of the text. The authors reviewed and edited the AI-assisted output as needed and take full responsibility for the content of the manuscript.

