## Supplemental Figures for "Progranulin deficiency impairs postnatal maturation of thalamic inhibitory neurons and alters disease-relevant behaviors"

### Supplemental Information

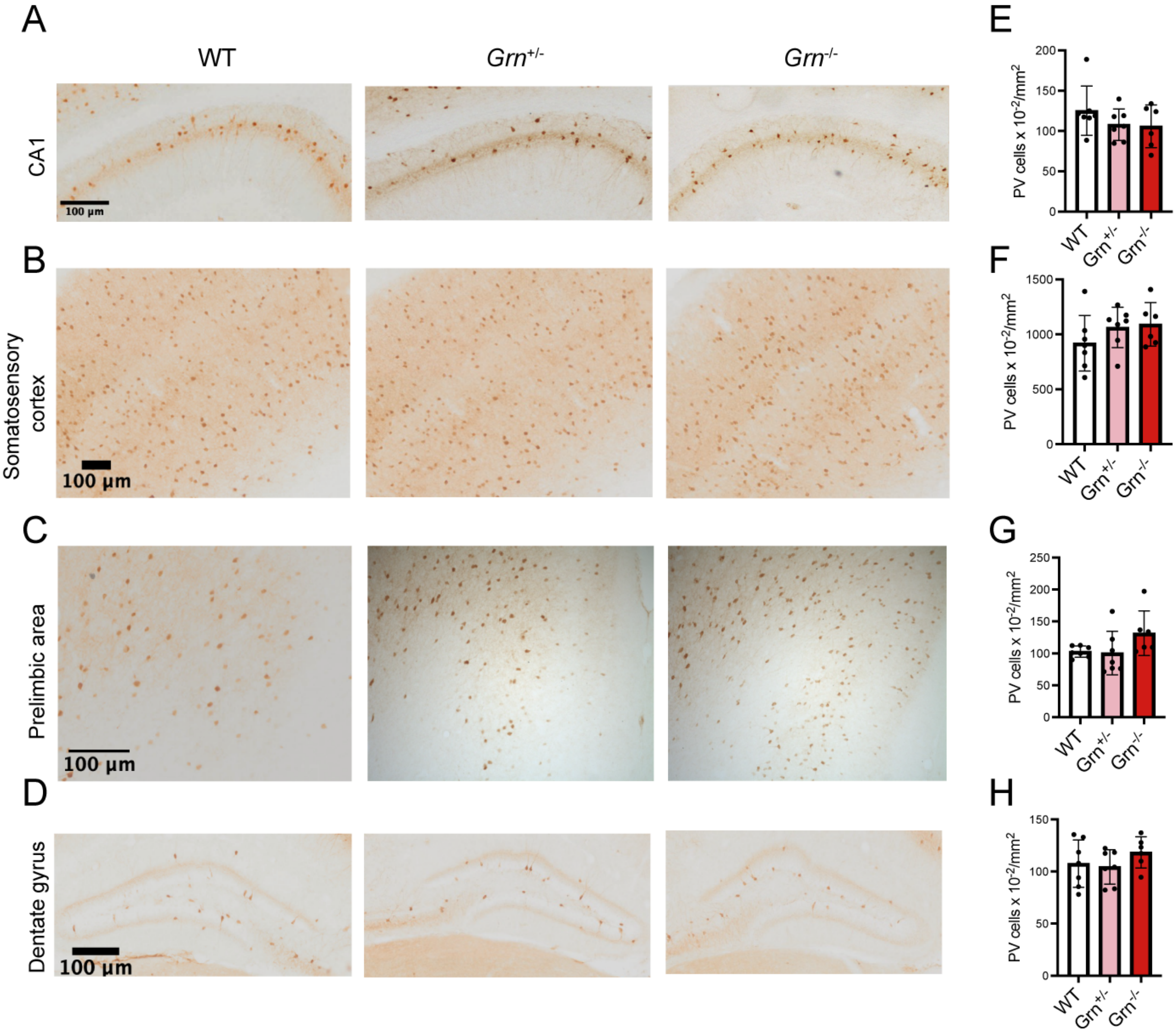



**Fig. S1.** Progranulin deficiency does not affect PV-positive neuron density in the hippocampal CA1, somatosensory cortex, prelimbic cortex, or dentate gyrus of male mice at P22. (**A–D**) Representative micrographs of PV immunoreactivity in the CA1 (A), somatosensory cortex (B), prelimbic cortex (C), and dentate gyrus (D) of male WT, $Grn^{+/-}$, and $Grn^{-/-}$ mice at P22. (**E–H**) Quantification of PV-positive neuron density in the CA1 (E), somatosensory cortex (F), prelimbic cortex (G), and dentate gyrus (H) of male WT, $Grn^{+/-}$, and $Grn^{-/-}$ mice at P22. n=6-8 mice per genotype. No statistical significance was found based on one-way ANOVA followed by Tukey’s multiple comparisons test.

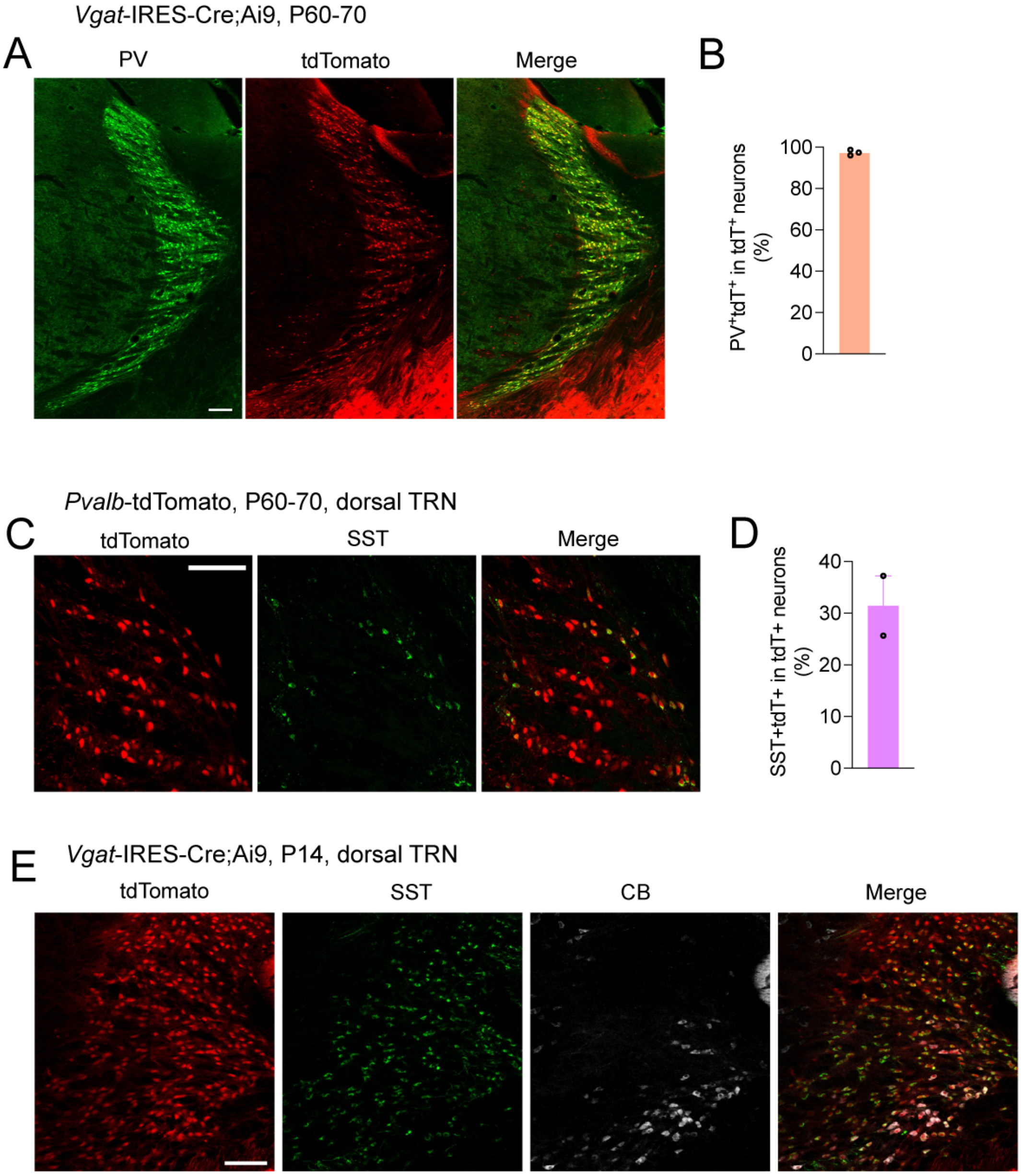


**Fig. S2.** TRN neuronal populations are distinguished by their neurochemical profiles. (**A**) Representative confocal images showing tdTomato expression and PV immunoreactivity in the TRN of an adult *Vgat*-IRES-Cre;Ai9 mouse. Scale bar, 100 µm. (**B**) Percentage of PV-positive neurons among tdTomato-positive neurons in the TRN of adult *Vgat*-IRES-Cre;Ai9 mice. n=3 mice of both sexes. (**C**) Representative confocal images showing tdTomato expression and somatostatin (SST) immunoreactivity in the dorsal TRN of an adult *Pvalb*-tdTomato mouse. Scale bar, 80 µm. (**D**) Percentage of SST-positive neurons among tdTomato-positive neurons in the TRN of adult *Pvalb*-tdTomato mice. n=2 mice. (**E**) Representative confocal images showing tdTomato expression and SST and calbindin (CB) immunoreactivity in the dorsal TRN of a *Vgat*-IRES-Cre;Ai9 mouse at P14. Scale bar, 100 µm.
